# Zone-selective steatosis in diet- and toxicant-induced mouse models is driven by distinct metabolic programs

**DOI:** 10.64898/2026.11.30.770187

**Authors:** Ashley P. Gilbert, Jaide A. Mickel, Srijana Shrestha, Keji Yuan, M. Yasir Zahoor, Jack R. Harkema, Rance Nault

**Author notes:** Authors contributed equally (Ashley P. Gilbert, Jaide A. Mickel). Corresponding author Rance Nault, Department of Pharmacology and Toxicology Michigan State University, 1355 Bogue St. B403 East Lansing, MI.

## Abstract

**Background & Aims:** The onset of steatosis in metabolic dysfunction-associated steatotic liver disease (MASLD) mouse models commonly develop in a zone-selective manner. However, the mechanisms that distinguish centrilobular steatosis from periportal steatosis are poorly understood. This study tests the hypothesis that centrilobular and periportal steatosis reflect distinct transcriptomic changes that are independent of etiological factors.

**Methods:** Male C57BL/6J mice were fed a Gubra-Amylin NASH (GAN) diet or treated with perfluorooctane sulfonic acid (PFOS) to model centrilobular steatosis (CS). To model periportal steatosis (PS), mice were fed a choline-deficient, L-amino acid-defined, high-fat diet (CDAHFD) or gavaged every four days with 2,3,7,8-tetrachlorodibenzo-*p*-dioxin (TCDD). Livers were collected after 84 days for histopathology review, multiplexed immunofluorescence imaging, and bulk RNA sequencing (RNAseq).

**Results:** Quantitative analysis of neutral lipids stained with BODIPY confirmed spatial patterns of steatosis across the CS and PS models while the Kupffer cell marker ADGRE1 revealed a decrease in zone-bias in PS models. RNAseq found zone-selective steatosis model specific perturbations in metabolic pathways disrupting lipid metabolism in CS models and lipid export in the PS models. While 129 and 1,734 differentially expressed genes were unique to either the CS or PS models, five genes (*Acaa1b*, *Hsd17b10*, *Inmt*, *Tpmt*, and *Bco1*) were changed in both models but showed opposite fold-changes irrespective of etiology.

**Conclusions:** Our findings suggest that changes in distinct metabolic programs underlies zone-selective onset of steatosis, providing evidence that centrilobular and periportal steatosis likely represent disease subtypes with implications for treatment and management.

## 1. Introduction

The spatial cellular organization of the liver is fundamental to its physiological functions. Hepatic lobules are polygonal structures that form the microarchitecture of the liver, consisting of a central vein at the center and portal triads (portal vein, hepatic artery, and bile duct) at each of the vertices [1]. Consequently, cells along the periportal-centrilobular axis experience gradients in oxygen, morphogens, and nutrients as the blood from the portal vein and hepatic artery mixes and eventually flows out via the central vein. Canonically classified into distinct zones (zone 1, periportal; zone 2, midzonal; zone 3, centrilobular), each zone has distinct metabolic processes, lipid composition, and responses to liver injury and regeneration [2–5]. In recent years, the importance of zonation in hepatic disease has become increasingly appreciated from differences in tumor phenotypes to the pathophysiological presentation of metabolic dysfunction-associated steatotic liver disease (MASLD) [6–8].

MASLD is the most common chronic liver disease, affecting more than 30% of the global population, and is expected to reach 55% by 2040 [9–11] Despite its prevalence, the role of hepatic zonation is rarely considered in the mechanism of MASLD pathogenesis, especially in the onset of lipid accumulation. Cell types implicated in MASLD progression, such as resident immune cells and stellate cells, show clear zonal distribution [12,13]. Similarly, morphogenic and metabolic pathways that either drive, maintain, or are characteristic of hepatic zonation (*e.g.*, Wnt/β-catenin, Hippo) are disrupted in MASLD patient samples [6]. Consequently, these pathways have been proposed to be mechanistically implicated in disease zonation. A strong case for the role of zonation as an important factor in human populations is the increased severity observed in periportal steatosis, which occurs with a higher incidence in pediatric cases compared than in adults [6,14]. These observations suggest that MASLD is a heterogeneous disease, likely reflected in the zonation of pathophysiologies, that remains poorly understood.

Rodent models of MASLD show little to no within-model heterogeneity in the zonation of disease onset, yet cross model differences are reported. Historically, dozens of rodent models have been used to investigate aspects of MASLD onset and progression, many of which have been thoroughly contrasted [15]. However, studies using these models rarely report zonation of steatosis, either because it was not evaluated or because the disease has progressed to a more severe stage where the liver shows panlobular steatosis along with inflammation and/or fibrosis. Based on the limited reporting of zone-selective steatosis onset in diet-induced models, those rich in fat, cholesterol, and/or carbohydrates are commonly reported to show a centrilobular steatosis [16–18]. Conversely, choline and/or methionine deficiency models are commonly shown to elicit a periportal onset [19–21]. Studies of toxicants have more frequently reported zonation of steatosis onset and similarly report model-specific zone-selectiveness. Emerging “forever chemicals” such as per- and polyfluoroalkyl substances (PFAS) produce a centrilobular onset, while 2,3,7,8-tetrachlorodibenzo-*p*-dioxin (TCDD) and valproic acid produce a periportal onset of steatosis [22–24].

Both dietary and environmental factors are associated with an increasing prevalence of liver injury and disease [25–27], yet little is known about whether zone-selective disease onset share mechanistic similarities. Given the phenotypic similarity, we hypothesized that centrilobular steatosis (CS) and periportal steatosis (PS) models reflect distinct perturbations in transcriptomic programs independent of etiological factors. Using pairs of diet- and toxicant-induced zone-selective steatosis, we show that despite the presence of etiology-specific changes, models of zone-selective steatosis show clear differences in the perturbation of key metabolic pathways. Specifically, while centrilobular steatosis is marked by the dysregulation of lipid biosynthesis and breakdown, periportal steatosis is associated with greater injury, and primarily affects the export pathway. Collectively, our study provides evidence that centrilobular and periportal steatosis emerge through distinct mechanisms, and that this heterogeneity could play a role in proposed MASLD subtypes [28–30].

## 2. Materials and Methods

### 2.1. Animals and treatment

Male C57BL/6J mice were received from Jackson Laboratory on postnatal day (PND) 25 and randomly housed in Innocages and Pure-o’Cel bedding with three mice per cage. Mice were maintained at 30–40% humidity under a 12-h light/dark cycle with *ad libitum* access to Harlan Teklad 22/5 Rodent Diet 8940 and water during acclimation. On PND 28, cages were randomly assigned to dietary or toxicant exposure groups, with each group receiving only one intervention (**Figure 1A**). Dietary groups received either Gubra-Amylin NASH diet (GAN) for 12 weeks or a choline-deficient, L-amino acid-defined, high-fat diet (CDAHFD) during the final 4 weeks. Toxicant groups received perfluorooctane sulfonate (PFOS; 0.3, 1, or 3 mg/kg/day) in drinking water containing 0.5% Tween-20 or 2,3,7,8-tetrachlorodibenzo-*p*-dioxin (TCDD; 1, 3, or 10 µg/kg) by oral gavage in sesame oil every 4 days. Controls (CON) received standard chow, 0.5% Tween-20 drinking water, and sesame oil gavage every 4 days. Catalog numbers and sources of diet and test chemicals are provided in **Table S1**.

**Figure 1:**
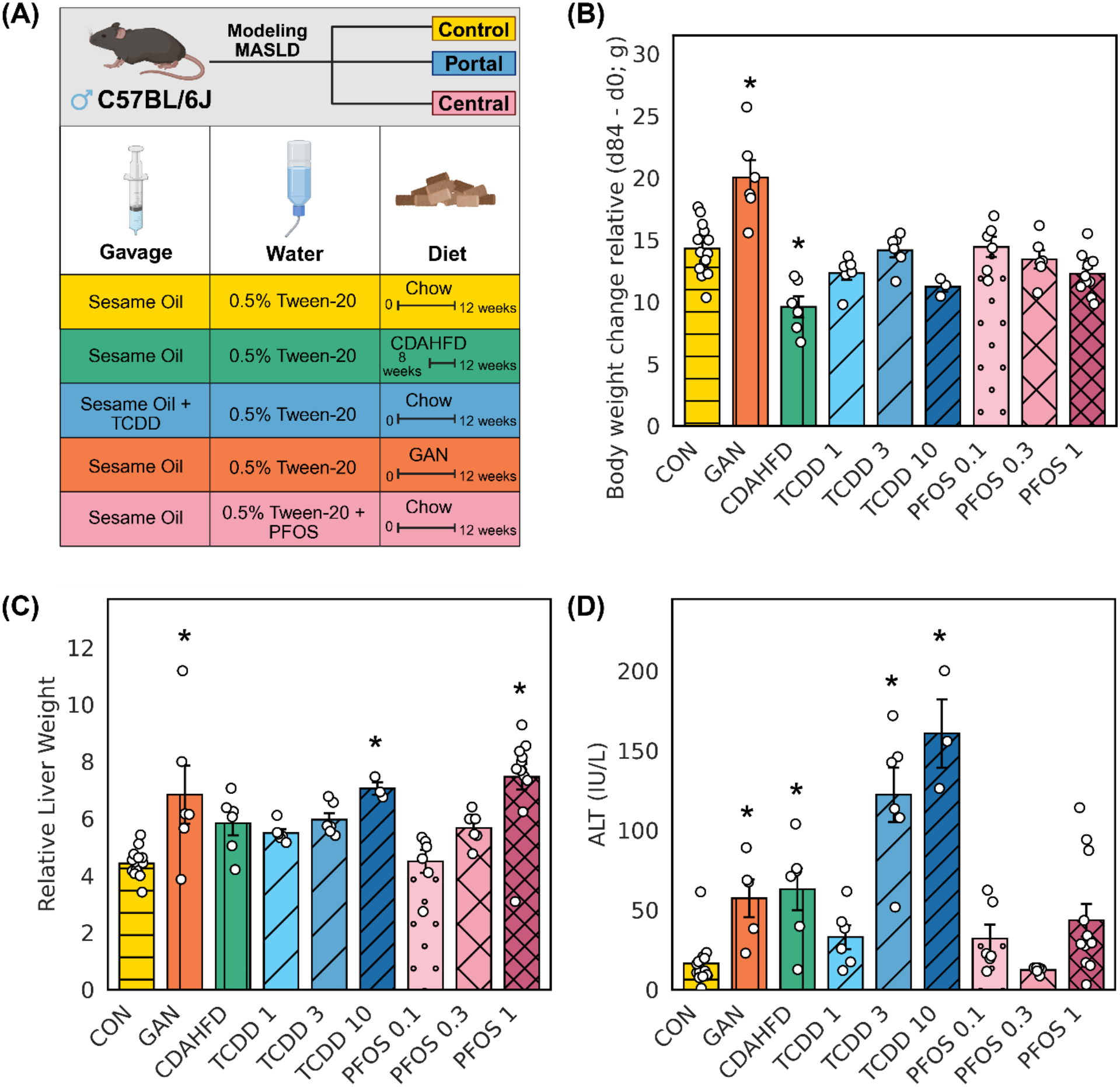
Study design and clinical chemistry across steatosis models. (A) Overview of the experimental study design. Mice were randomly assigned to control (CON), CDAHFD, TCDD, GAN, or PFOS treatment groups. Treatments were administered for 12 weeks, except CDAHFD, which was provided during the final 4 weeks, as indicated by the black bars. (B) Body weight change at day 84 (terminal) relative to day 0. (C) Relative liver weight (RLW; liver weight normalized to body weight). (D) Serum alanine aminotransferase (ALT) activity. Bars represent mean ± SEM, with individual biological replicates shown as open circles. Statistical significance was determined by one-way ANOVA followed by Dunnett’s *post hoc* test. Asterisks (*) indicate significant differences compared with the CON group (adjusted p ≤ 0.05).

Multiple toxicant doses were evaluated because the relationship between exposure conditions and steatosis onset has not previously been well established. Although all data are reported, the main text focuses on treatment groups exhibiting steatosis without progression to steatohepatitis or fibrosis (GAN, CDAHFD, 1 mg/kg PFOS, and 3 µg/kg TCDD). This selection enabled comparison of spatial steatosis patterns across etiologies at a similar stage of disease progression, rather than direct comparison of treatment or dose effects.

On PND 112 (84 days after treatment initiation), mice were euthanized by CO₂ asphyxiation, and serum was collected by cardiac puncture. Livers were immediately collected, with portions of the left lobe fixed in 10% neutral-buffered formalin at room temperature or embedded in optimal cutting temperature (OCT) compound and flash frozen in methylbutane chilled on dry ice. Remaining liver tissue was snap-frozen in liquid nitrogen and stored at −80°C. At least six mice were assigned per treatment group based on prior studies and experimental experience. Larger sample sizes for CON (n = 15) and PFOS 1 (n = 11) resulted from inclusion of controls in each optimization cohort and additional PFOS samples generated for a parallel study with the exact same study design. The highest PFOS and TCDD doses had fewer animals due to substantial weight loss or advanced liver pathology. No samples were excluded from analyses unless explicitly stated. All animal procedures were conducted between Zeitgeber times ZT00 and ZT03, approved by the Michigan State University Animal Care and Use Committee (PROTO202300336), and reported in accordance with ARRIVE guidelines [31].

### 2.2. Serum biochemical analyses

Serum alanine aminotransferase (ALT) activity and glucose levels were measured using commercially available colorimetric assay kits (**Table S1**). For ALT activity, 10 µL of serum was added to 250 µL of working reagent and absorbance measured at 340 nm over a 30-minute interval. For glucose, 1 µL of serum or standard was added to 100 µL of working reagent and incubated at 37°C for 10 min. Absorbance was measured at 500 nm. All serum assays were performed in triplicate and measured using a Synergy spectrophotometer (Bio-Tek Gen 5 2.09) and concentrations were calculated according to manufacturer’s instructions.

### 2.3. Immunohistochemistry and immunofluorescence

Liver sections from the left lateral lobe were paraffin embedded, sectioned, and stained with Hematoxylin and Eosin (H&E) for general histological review at the Van Andel Institute Pathology and Biorepository Core (Van Andel Institute, Grand Rapids, MI). Two 10 µm sections separated by 50 µm were evaluated. Slides were digitized using a Leica Aperio AT2 digital scanning system and are deposited in BioImage archive (*embargoed*). Each slide was blindly evaluated by a board-certified veterinary pathology using semi-quantitative scoring of periportal and centrilobular severity for steatosis, inflammation, and necrosis as well as biliary hyperplasia, hepatocyte hyperplasia, and hepatocyte hypertrophy. Scores ranged from 0 – 5 representing absence, minimal, mild, moderate, marked, or severe pathology.

Multiplexed immunofluorescence imaging was performed following a modified version of the manual iterative bleaching extends multiplexity (IBEX) method for the incorporation of lipid droplet imaging [32,33]. Briefly, fresh frozen sections of the hepatic left lateral lobe were cryo-sectioned at 10 µm thickness and stained for neutral lipids using BODIPY 493/503 (2mM) for 40 min at room temperature, protected from light. Sections were then fixed using ice-cold Cytofix (1:4) for 20 min at room temperature, protected from light. Following BODIPY staining and fixation, the IBEX protocol was used to stain nuclei (Hoechst; 1:1000), portal hepatocytes (ASS1; 1:100), quiescent stellate cells (GFAP; 1:100), central hepatocytes (GLUL; 1:100), activated stellate cells (ACTA2; 1:50), and macrophage (ADGRE1; 1:50). Markers were selected to define zonation and identify cell types/states commonly implicated in MASLD. Images were obtained using a Leica Thunder microscope (MSU IQ microscopy core facility) in 3 cycles. Following the final cycle, coverslips were removed, and slides were stained with H&E at the MSU Investigative Histopathology Laboratory and digitized on an Olympus VS2000 Research Slide Scanner for gross pathology reference.

### 2.4. Quantitative evaluation of zonal immunofluorescence signal

IBEX imaging was performed in three cycles. *Cycle 1* included Hoechst, BODIPY, ASS1, and GFAP. *Cycle 2* included Hoechst, GLUL, and ACTA2. *Cycle 3* included Hoechst and ADGRE1. Image registration for each imaging cycle was performed as previously described for IBEX.[32,33] Whole slide images from each IBEX cycle were converted to Imaris format (Imaris software, Oxford Instruments) and subsequently to Zarr format using Bio-Formats (bioformats2raw). Each cycle was padded to standardize image dimensions prior to registration. Cycles were aligned using the Hoechst channel as fiducial for affine registration implemented in the SimpleITK-based sitkibex framework (https://github.com/niaid/sitk-ibex), and registered channels were merged into a single multi-channel NRRD file for downstream analysis and manual annotation of centrilobular and periportal vessels using QuPath [34]. Vessel annotations were exported as geojson files to determine the lobule boundaries and estimation of portality scores.

For quantitative evaluation, each fluorescence channel was first normalized using the FLINO method previously described [35] in which the image was partitioned into fixed size tiles (32.2 µm × 32.2 µm for low abundance features; 160.9 µm × 160.9 µm for punctate features; 321.9 µm × 321.9 µm for more dispersed signal) and each tile was normalized using its median intensity. Lobule boundaries were then inferred from the periportal marker ASS1 by thresholding and converting the resulting network into closed polygonal lobules. Polygons containing multiple centrilobular vessels were further subdivided using a Voronoi-based nearest-seed partitioning believed to best represent liver lobular 2D structure [1]. Lobules not containing a centrilobular vessel were excluded from analysis. Finally, pixel-wise portality was computed within each lobule as previously described [36] from distance transforms to the nearest central and portal regions yielding values between 0 (most centrilobular) and 1 (most periportal). Normalized intensities were then summarized as a function of portality for downstream zonation analyses. Two GAN samples were excluded from quantitative analysis due to clear tissue quality challenges (insufficient tissue or imaging artifacts); however, all whole slide images are available in BioImage archive for transparency (*embargoed*).

For each sample and channel, portality score matched pixel intensities were used to calculate mean signal across 100 evenly spaced bins and generalized additive models (GAMs) were fit using Restricted Maximum Likelihood estimation to model intensity as a smooth function of continuous portality scores. To identify specific regions along the portality axis where treatment groups significantly differed, an interval testing procedure (ITP) was applied to the GAM-predicted curves using 1000 permutations which controls the family-wise error rate across the continuous portality [37,38], implemented using the fdatest package in R (v4.5.1).

### 2.5. RNA sequencing and analysis

For isolation of total RNA, ∼100 mg of frozen liver tissue from 5 randomly selected mice per treatment group was added to 600 µL TRIzol reagent and ½ mm zirconium oxide beads, then homogenized using a Next Advance Bullet Blender following by addition of 120 µL chloroform. The tube was shaken vigorously by-hand for a minute and left to rest at room temperature for 3 minutes before centrifuging (12,000 x *g*, 15 minutes, 4 °C), and the supernatant transferred to a new tube. Next, 200 µL acid phenol chloroform solution was added then centrifuged (12,000 x *g*, 10 minutes, 4 °C). The supernatant was transferred to a new tube containing 100 µL ice-cold isopropanol and left in the -20 °C freezer overnight, after which it was centrifuged (12,000 x *g*, 15 minutes, 4 °C) and the isopropanol removed. The RNA pellet was washed with ice-cold 70% ethanol and the pellet resuspended in 80 µL RNA storage solution. RNA quality was determined using TapeStation before undergoing 150bp paired-end sequencing on a NovaSeq X.

Following read QC, raw sequencing reads were aligned to the mouse reference genome GRCm39 using STAR (v2.7.11). Differential expression analysis was performed using DESeq2 in R (v4.3.2). Genes were considered differentially expressed when |fold-change| ≥ 1.5 and adjusted p ≤ 0.05. Gene set enrichment analysis (GSEA) was run in Python (v3.11.10) on gene sets from the Gene Set Knowledgebase (GSKB) and more previously published sources [39,40]. Reported results were filtered for KEGG pathways. Transcription factor (TF) activation analysis using DecoupleR was performed in R using the CollecTRI database of regulatory interactions for mouse [41].

### 2.6. Statistical analyses and visualization

The 3 mg/kg PFOS group was excluded for all statistical analyses as it elicited overt toxicity. For individual continuous endpoints, data were evaluated for normality and homogeneity of variance using the Shapiro-Wilk of model residuals with evaluation of Q-Q plot and Brown-Forsythe test, respectively. Differences were assessed by one-way analysis of variance (ANOVA) using treatment as factor followed by a Dunnett’s *post hoc* test for comparison to the CON group when assumptions were met. Endpoints with unequal variance were evaluated by Welch’s t-test with Holm correction. When appropriate, data were log-transformed to improve normality. Analyses were performed using the Python SciPy and statsmodels packages. Differences were considered significant when the p-value was ≤ 0.05. Figures were generated using the Python matplotlib and seaborn packages. Labeling and panel annotations were cleaned up using Adobe Illustrator. Workflows and diagrams were created using BioRender.

### 2.7. Data and code availability

All raw and processed data are publicly available in Figshare (*embargoed*). Digitized FFPE H&E and IBEX cycles are deposited in BioImage archive under accession ID *embargoed*. Bulk RNA sequencing data is deposited in the Gene Expression Omnibus (*embargoed*). The IBEX analysis code is maintained in Github (*embargoed*), and the version used here is assigned a persistent identifier in Zenodo (*embargoed*).

## 3. Results

### 3.1. Gross morphology & serum biochemistry

Body weights were monitored daily throughout the study period (**Figure S1**). The GAN treatment group showed a larger body weight increase over the study period than the CON group while the CDAHFD showed a smaller increase (**Figure 1B**). A sudden but consistent loss of body weight in the 3 mg/kg/day PFOS group, as well as the death of one mouse, indicated overt toxicity (**Figure S1**). Relative liver weights (RLWs) were higher in the GAN diet, 1 mg/kg/day PFOS, and 10 µg/kg TCDD treatment groups (**Figure 1C**). RLW changes for toxicant exposure models were dose-dependent up to 2.4- and 1.6-fold for the PFOS and TCDD groups respectively. Serum ALT activity was elevated predominantly in the periportal steatosis (PS) models by up to 3.9 and 9.8-fold in CDAHFD and TCDD groups, respectively, as well as 3.5-fold in the GAN group (**Figure 1D**). The observed 6.2-fold ALT activity increase in the 3 mg/kg/day PFOS group was not considered associated with zone-selective steatosis due to the overt toxicity. Conversely, the 10 µg/kg TCDD treatment showed the highest serum ALT activity among all groups, although it was not associated with overt toxicity (*i.e.*, absence of sudden weight loss or death). Serum glucose was decreased in the 10 µg/kg TCDD treatment group (**Figure S2**).

### 3.2. Histopathology & Immunofluorescence

Histological evaluations were performed in a zone-aware manner to clearly identify zone-selective changes (**Figure 2, Table S2**). The centrilobular steatosis (CS) models only had evidence of steatosis. Despite aiming to use a timepoint with zonated steatosis, GAN showed panlobular steatosis at 12 weeks (**Figure 2C**). To determine whether GAN does lead to zonated onset we examined a 2- and 6-week time point which confirmed centrilobular onset of steatosis at 2 weeks (**Table S2, Figure S3**). PFOS showed a dose-dependent increase in severity of centrilobular steatosis with no evidence of periportal steatosis up to 3 mg/kg/day (**Figures 2D, Table S2**). Conversely, both PS models CDAHFD and 3 µg/kg TCDD showed prominent periportal steatosis with some evidence of centrilobular steatosis in the CDAHFD group (**Figures 2E-F**). The PS models also developed inflammation localized in the periportal region of the CDAHFD group, and in both regions of the TCDD group.

**Figure 2:**
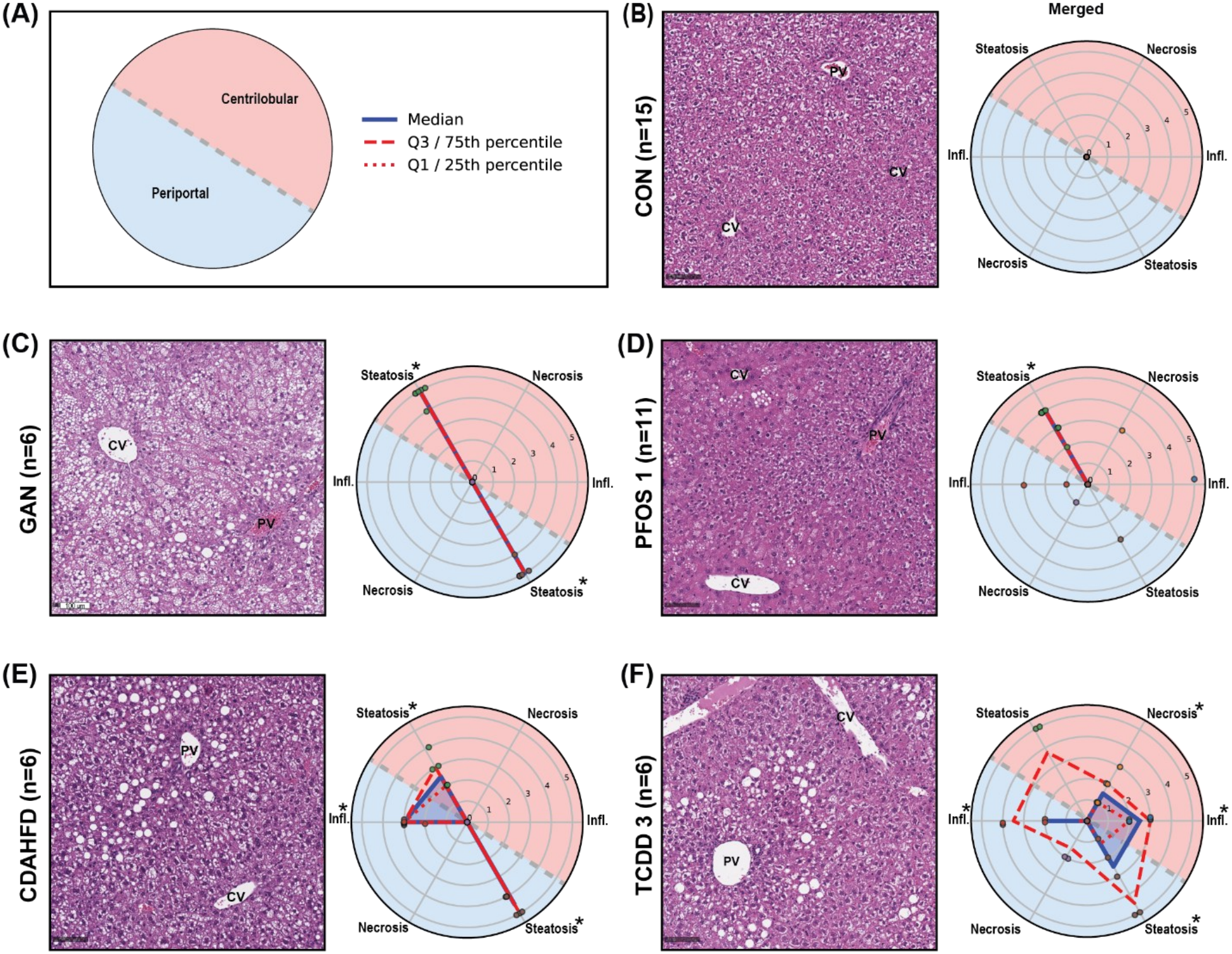
Representative photomicrographs and zonal histopathology severity scores. (A) Diagram and legend for visualization of histopathology score radar plots of the centrilobular and periportal regions. Representative H&E photomicrographs and scores are shown for (B) CON, (C) GAN, (D) PFOS (1 mg/kg/day), (E) CDAHFD, and (F) TCDD (3 µg/kg) treatment groups. Each point represents the score for an individual animal. Asterisks (*) indicate a significant difference (p-value ≤ 0.05) compared to the CON group determined by Kruskal–Wallis test followed by Dunn’s *post hoc test*. Scale bars represent 100 µm. Whole slide images for all replicates are deposited in BioImage archive (accession *embargoed*), and scores for all dose groups are found in Figshare (*embargoed*). Abbreviations; CV = central vein, PV = portal vein, Infl = inflammation.

Immunofluorescence imaging of BODIPY, paired with staining of zonation markers, was used to show distinct treatment and dose-dependent steatosis patterns (**Figure 3**). In GAN, BODIPY lipid droplets were large (macrovesicular) and panlobular at 12 weeks (**Figure 3C**) whereas the 1 mg/kg/day PFOS group showed centrilobular macrovesicular steatosis (**Figure 3D**). At a PFOS dose of 0.3 mg/kg/day, minimal microvesicular steatosis was present in the midzonal and centrilobular regions. In contrast, CDAHFD produced prominent macrovesicular steatosis in the periportal region (**Figure 3E**). Steatosis in livers from the 3 µg/kg TCDD group found macrovesicular steatosis primarily in the midzonal region and microvesicular steatosis extending into the periportal region (**Figure 3F**).

**Figure 3:**
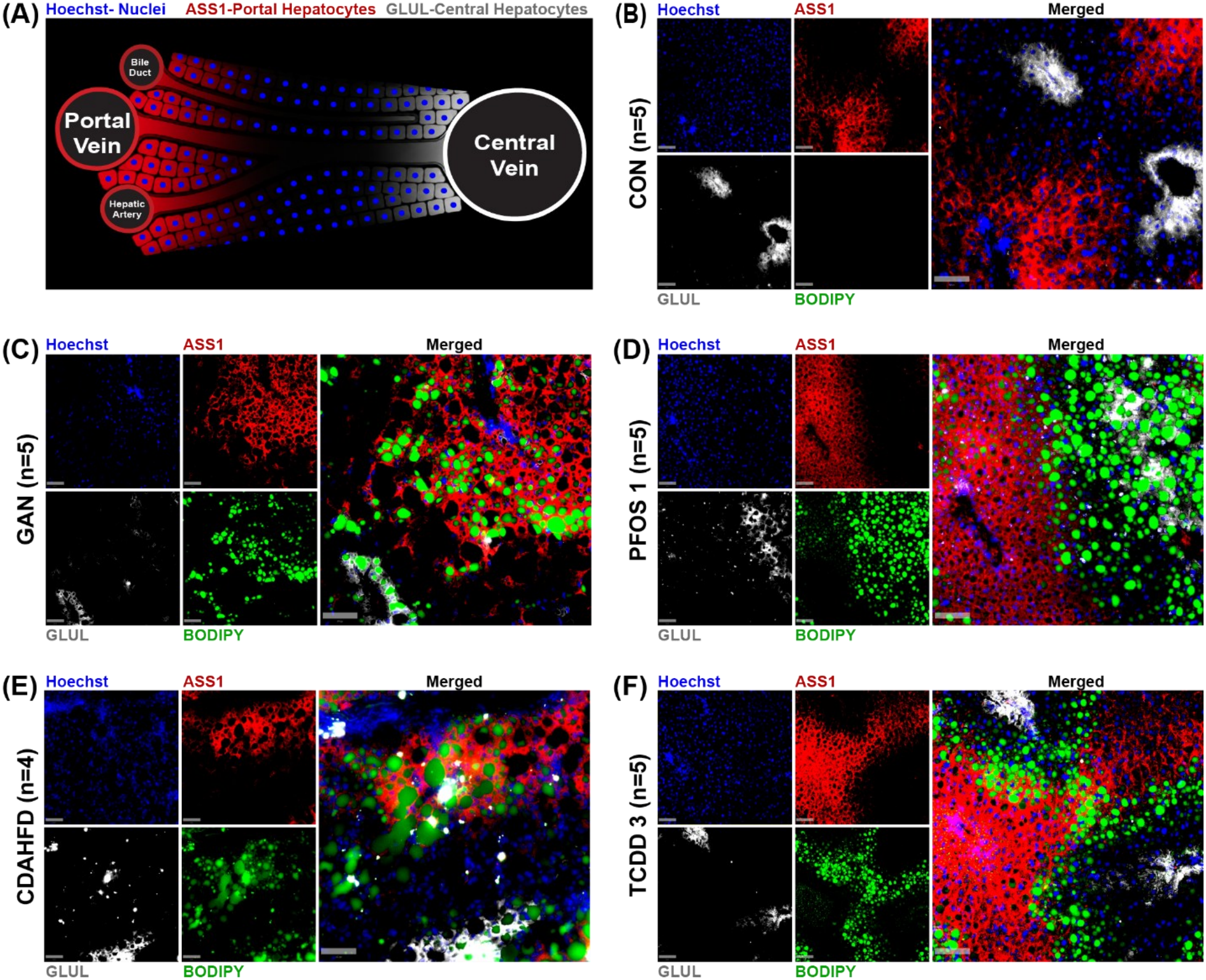
Representative photomicrographs of neutral lipid droplets and their localization near canonical zonation markers. (A) Schematic illustration of hepatic lobular zonation along the portal-to-central axis with ASS1 marking periportal hepatocytes (red) and GLUL marking pericentral hepatocytes (white) with nuclei stained by Hoechst (blue). Representative IBEX images from BODIPY staining in liver sections from (B) CON, (C) GAN, (D) PFOS (1 mg/kg/day), (E) CDAHFD, or (F) TCDD (3 µg/kg) treatment groups. The right expanded image shows merged nuclei and zonation markers along with BODIPY neutral lipid staining (Hoechst – blue; ASS1 – red; GLUL – white; BODIPY – green). Scale bar represents 64 µm. Whole slide images for all replicates are deposited in BioImage archive (*embargoed*).

### 3.3. Quantitative evaluation of zonal immunofluorescence features

Whole-tissue imaging of zonation markers ASS1 (periportal) and GLUL (centrilobular) were used to computationally define hepatic lobule boundaries (**Figures 4A**). Subsequently, pixel-wise portality mapping (0 = centrilobular, 1 = periportal) was performed to quantitatively evaluate the zonal distribution patterns across the periportal-centrilobular axis (**Figure 4B**). ASS1 and GLUL staining consistently showed the expected reciprocal zonal distribution (**Figure 4C**) validating the computationally inferred lobule boundaries. Moreover, lobular areas were consistent with previous estimates in mice (**Figure 4D**) [36]. While ASS1 did show differences in zonation pattern in the midzonal region within PFOS 1 mg/kg/day group, the zonation pattern remained robust (**Figures 5A, S4**).

**Figure 4:**
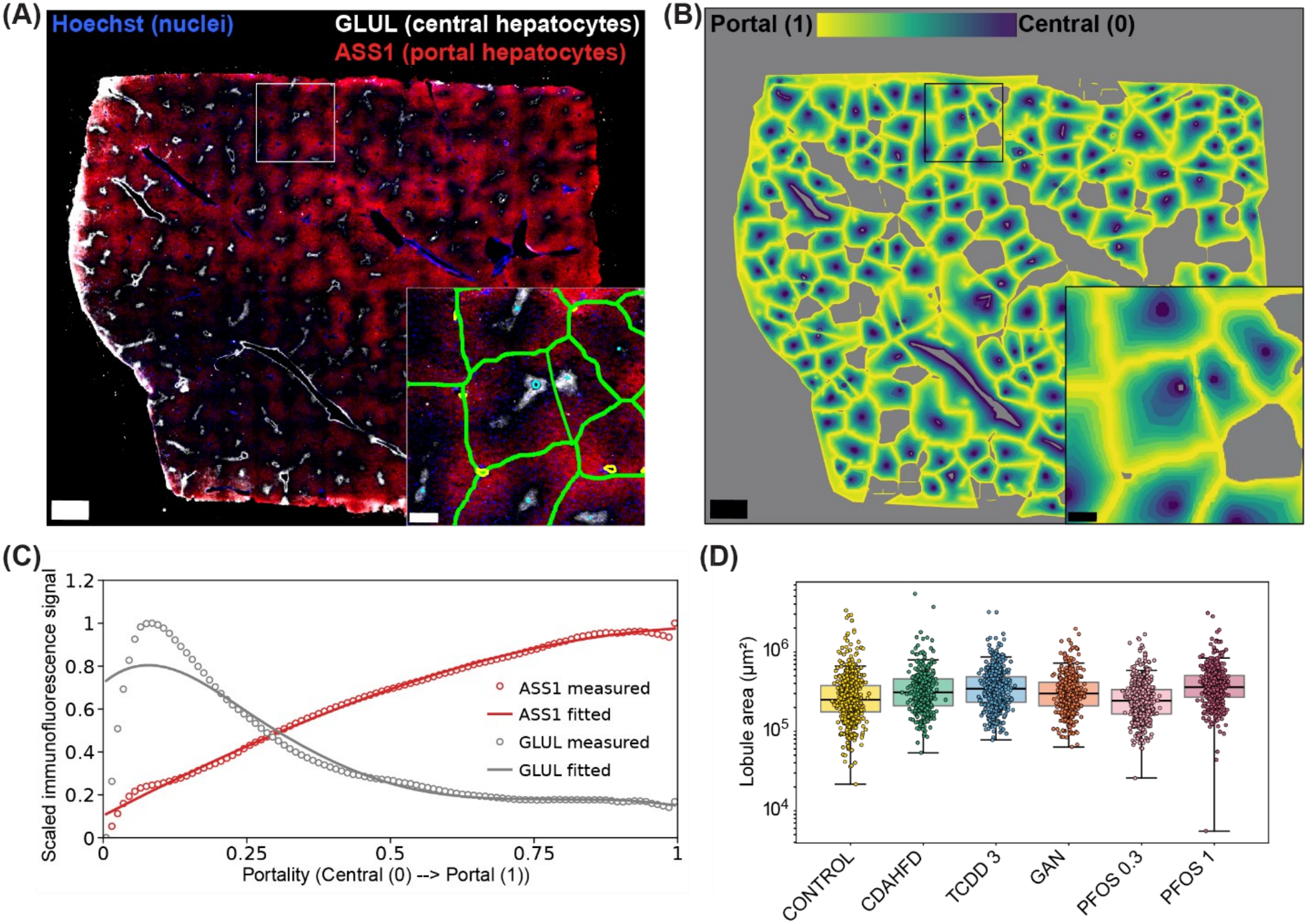
Computational mapping of portality scores. (A) Representative whole tissue IBEX image of zonation markers ASS1 (red) and GLUL (white) with manually annotated central veins (cyan) and periportal vessels (yellow). Computationally inferred lobule boundaries (green) based on manual annotations of vessels (magnified image). (B) Lobule boundaries are used for pixel-wise portality scoring based on the nearest centrilobular (purple) or periportal (yellow) pixel. Grey areas represent excluded areas from analysis. (C) Representative reciprocal signal of ASS1 and GLUL across the computationally determined lobules of a representative control sample validating spatial assignments. Points represent true binned values and the lines represent the GAM fit to the binned values. (D) Distribution of inferred lobule sizes across treatment groups. Points represent individual lobules, and boxplots summarize the median and interquartile range for each group. Scale bar represents 620 µm (whole-slide image) or 160 µm (magnified image). No significant group differences were seen in lobule size using a Kruskal-Wallis test of median lobule size followed by Dunn’s *post hoc test*. Whole slide images, as well as vessel annotations, for all replicates are deposited in BioImage archive (*embargoed*).

**Figure 5:**
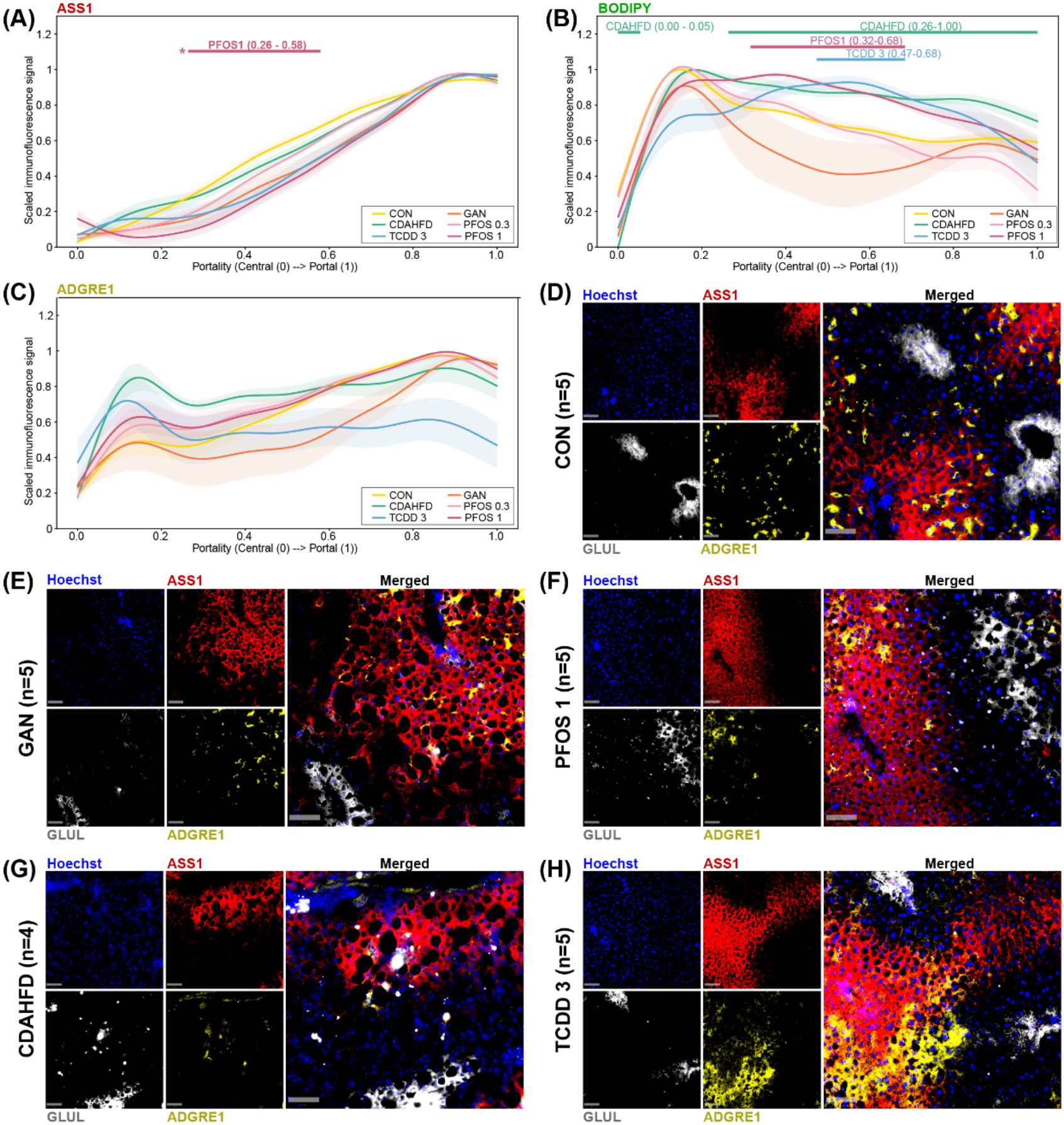
Comparison of spatially resolved immunofluorescence signal in periportal and centrilobular models of steatosis. Generalized additive model (GAM) fitted curves showing normalized signal for (A) ASS1, (B) BODIPY, or (C) ADGRE1 across the periportal-centrilobular axis. A portality score of 0 represents the central region and 1 represents the portal region. Shaded ribbons represent confidence intervals. Colored horizontal lines indicate significantly different (p ≤ 0.05) intervals compared to the control group. Representative IBEX images from ADGRE1 staining in liver sections from (D) CON, (E) GAN, (F) PFOS (1 mg/kg/day), (G) CDAHFD, or (H) TCDD (3 µg/kg) treatment groups. The right expanded image shows merged nuclei and zonation markers along with ADGRE1 macrophage staining (Hoechst – blue; ASS1 – red; GLUL – white; ADGRE1 – yellow). Scale bar represents 64 µm. Whole slide images for all replicates are deposited in BioImage archive (*embargoed*).

No differences were observed in the zonal signal of BODIPY with GAN (**Figure 5B**) due to the use of min-max scaling normalization to reduce the influence of absolute intensity, instead emphasizing the zonal distribution patterns. Imaging clearly showed more total signal in GAN compared to CON. PFOS (1 mg/kg/day) displayed more prominent BODIPY signal on the centrilobular side of the midzonal region (portality scores: 0.32 – 0.68), in agreement with onset of centrilobular steatosis. CDAHFD showed lipid distribution with a periportal bias with changes spanning the midzonal and periportal regions (portality scores: 0.26 – 1.00). TCDD (3 µg/kg) demonstrated midzonal-to-periportal BODIPY patterns with changes in the midzonal region with strong periportal signal (portality scores: 0.47 – 0.68). All groups showed a peak in the centrilobular region, attributable to tissue autofluorescence.

ADGRE1 (F4/80) positive macrophages showed periportal enrichment across treatment groups consistent with reported hepatic Kupffer cell localization (Gola et al. 2021) (**Figure 5C-H**). Both CDAHFD and TCDD (3 µg/kg) showed trends towards changes in zonal distribution of ADGRE1 compared to control (**Figures 5G-H**). Specifically, increases in the centrilobular region were seen in both groups resulting in a smaller zone bias in F4/80 positive macrophage. F4/80 staining in the centrilobular region was even more evident at 10 µg/kg TCDD (BioImage archive *embargoed*). Min-max scaling similarly emphasizes the zonal distribution in these analyses and examination of total signal in both treatment groups is consistent with increased inflammation for both CDAHFD and TCDD.

### 3.4. Bulk RNA sequencing

Principal component analysis (PCA) was used to compare sample-wise treatment effects (**Figure 6A**). PC1 and PC2 accounted for 17.9% and 9.60% of the variance, respectively, and showed clear grouping of CS and PS models irrespective of etiology (diet vs. toxicant) or dose. Grouping of CS model samples with CON samples reflects the substantially smaller number of differentially expressed genes (DEGs). However, by incorporating PC3, which accounts for 8.0% of the variance, we see clearer separation between the CON and CS samples (**File S1**).

**Figure 6:**
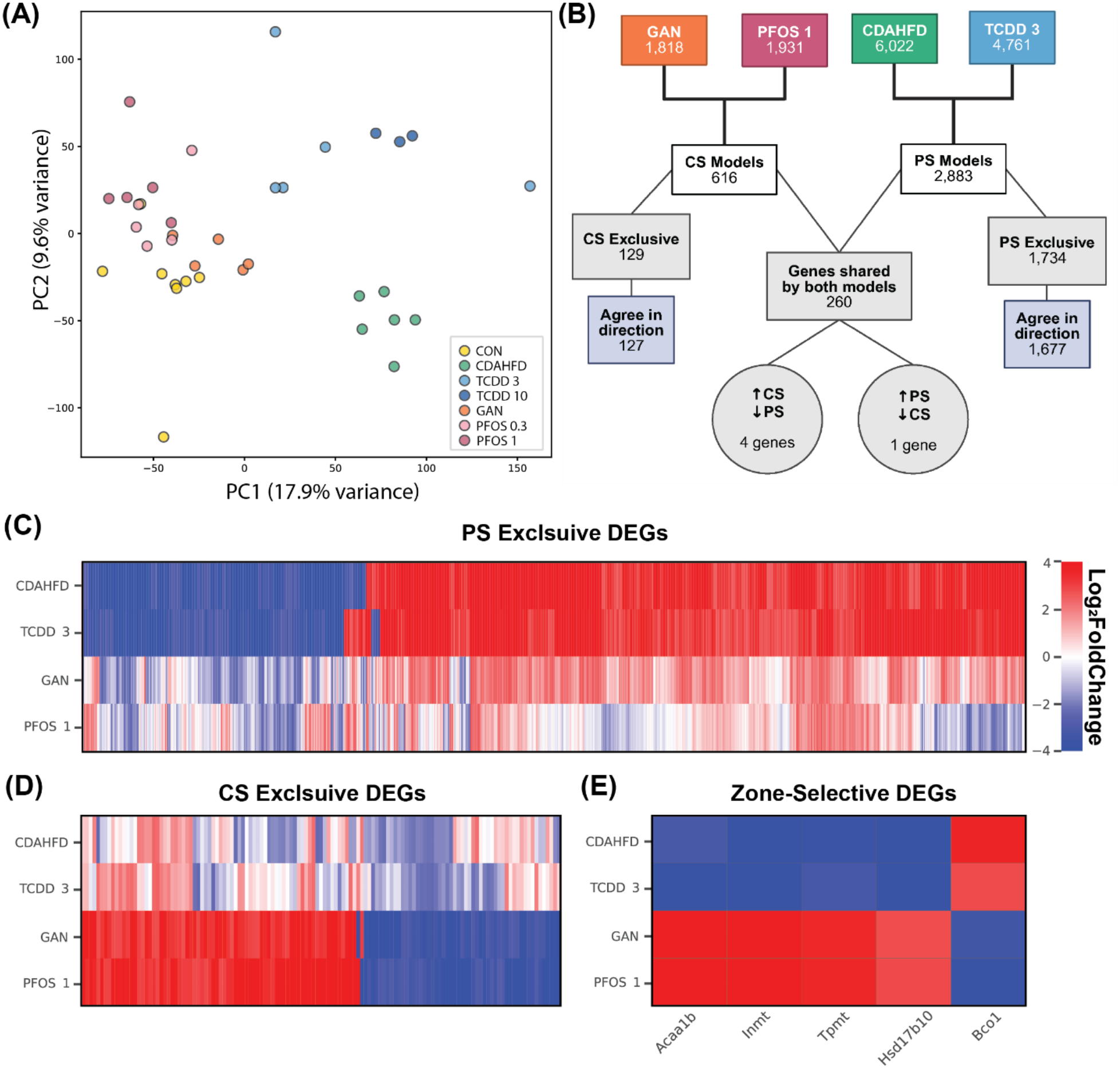
Treatment group and model-selective differential gene expression. (A) Principal component analysis (PCA) of normalized counts performed using the python scikit-learn package for all treatment groups except PFOS (3 mg/kg/day) which was excluded due to overt toxicity. The first two principal components are shown with percent variance on the axis labels. (B) Flow diagram representing the number of differentially expressed genes (DEGs) when filtered by expression to identity common and model specific responses. Heat maps are shown for DEGs that are (C) exclusive to PS models (D) exclusive to CS models, or (E) show opposite directions of changes between PS and CS models. Color scale represents the log2(fold-change) relative to the CON group. Red represents upregulation while blue indicates downregulation.

Subsequent transcriptomic analyses focused on the lowest dose groups in which the onset of steatosis was clearly present to simplify interpretation (**Figure 6B, Table S3**). In the CS models, a total of 1,818 (1,031 up-regulated, 787 down-regulated) were differentially expressed in the GAN diet-fed group and 1,931 (1,100 up-regulated, 831 down-regulated) for 1 mg/kg/day PFOS-treated mice. For PS models, there were 6,022 (3,333 up-regulated, 2,689 down-regulated) DEGs in CDAHFD diet-fed mice, and 4,761 (3,065 up-regulated, 1,696 down-regulated) in 3 µg/kg TCDD-treated mice. Across the CS models, 616 DEGs were common, 129 of which were exclusive to CS models. Of those 129 exclusive genes, 127 agreed in the direction of change (74 upregulated, 53 downregulated). Across PS models, 2,883 DEGs were common with 1,734 being exclusive while 1,677 agreed in the direction of change across PS models (1,197 upregulated, 480 downregulated).

DEGs specific to zone-selective steatosis model broadly agreed in the direction of changes (**Figure 6C-E**). Examination of largest changes found genes *Abcg5* (14.4-fold), *Adam11* (14.2-fold), and *Abcg8* (11.2-fold) in the GAN group and *Acaa1b* (12.0-fold), *Pls1* (11.7-fold), and *Adam11* (11.7-fold) in the 1 mg/kg/day PFOS-treated group. For the PS models, genes *Col1a2* (13.1-fold), *Col3a1* (13.0-fold), and *Ctss* (13.0-fold) showed the greatest fold changes in the CDAHFD diet-fed group, while *Cyfip2* (37.3-fold), *Cyp1a1* (33.4-fold), and *Cyp1a2* (23.9-fold) showed the greatest fold changes in the 3 µg/kg TCDD-treated group. Notably, only 5 genes showed clear and robust disparate changes in expression between CS and PS models (**Figure 6E**). Genes *Acaa1b* (Acetyl-CoA acyltransferase 1b), *Inmt* (Indoethylamine N-methyltransferase), *Hsd17b10* (Hydroxysteroid 17-b dehydrogenase 10 *aka Hadh2*), and *Tpmt* (Thiopurine S-methyltransferase) were induced in CS models and repressed in PS models. Conversely, *Bco1* (β-carotene oxygenase 1) was upregulated in the PS models and downregulated in the CS models.

### 3.5. Functional enrichment analyses

Gene set enrichment analysis (GSEA) was used to investigate the perturbation of KEGG metabolic pathways (**Figure 7A**). Ranked by the largest difference between the median NES of the CS and PS models, clear differences in several pathways were observed (**Tables S4**). Pathways with the largest difference included fatty acid metabolism, peroxisomes, and valine, leucine, and isoleucine degradation, each of which had a positive NES across CS models and negative NES across PS models. Selectiveness for either CS or PS models was also reflected in perturbation of PPAR signaling, tryptophan, and propanoate metabolism characterized by gene induction in the CS models and repression in the PS models. No KEGG pathway showed overall induction in PS models and repression in CS models, although several inflammation pathways had a positive NES in the PS models along with GAN, and overall repression with PFOS (**Table S4**).

**Figure 7:**
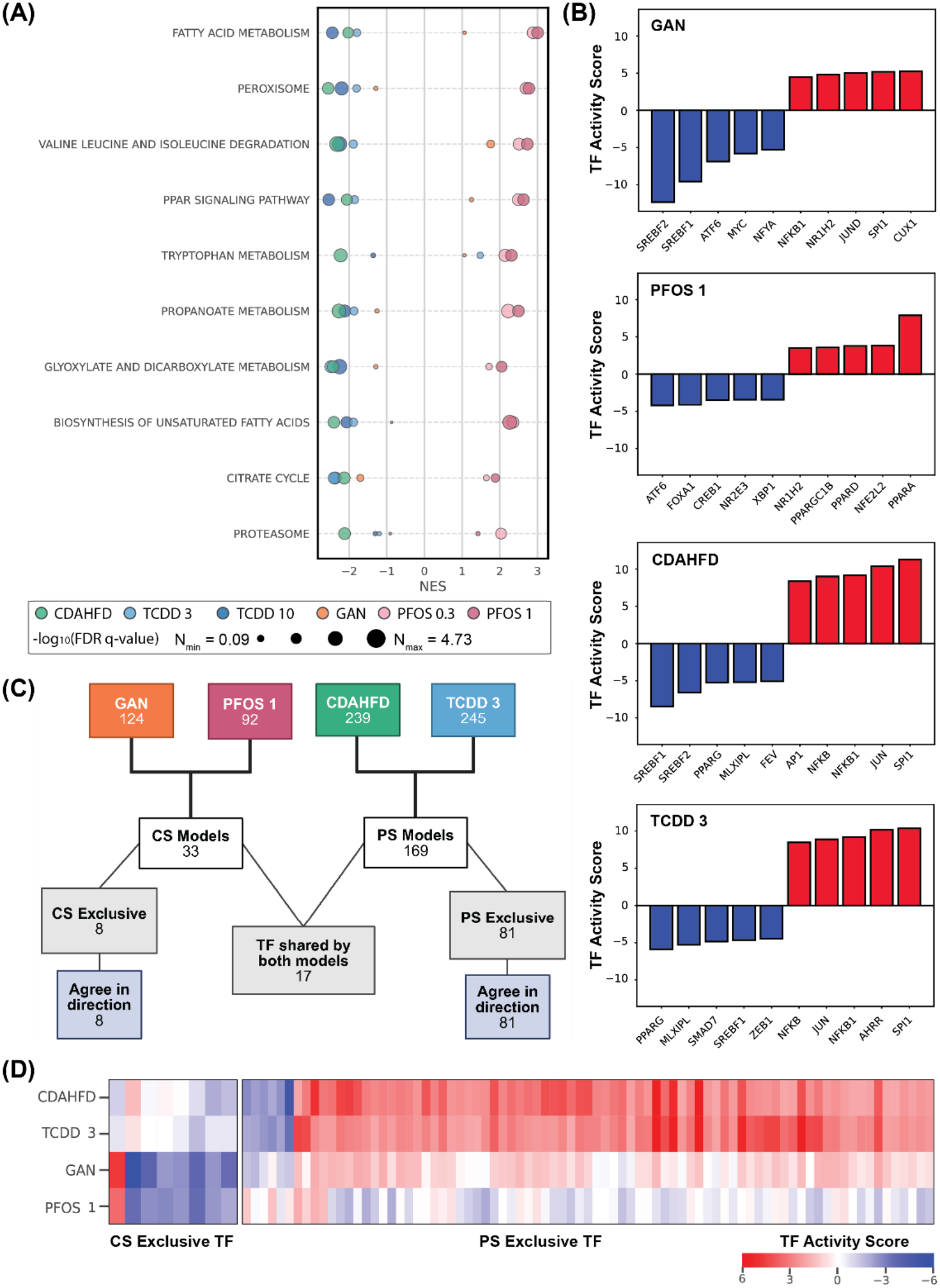
Treatment group and model-selective functional changes determined from transcriptomic analyses. (A) Top 10 KEGG pathways based on absolute median NES distance between CS and PS models. Dot size represents -log10(FDR q-value). (B) Top 5 increased (red) and decreased (blue) DecoupleR inferred transcription factor (TF) activity changes in CS and PS models. (C) Flow diagram representing the number of TFs with altered activity to identity common and model specific responses. (D) Heat map of TF activity scores exclusive to CS or PS models. Color scale represents the activity score.

To infer potential differences at the regulatory level, transcription factor (TF) activity was estimated using DecoupleR. In the GAN diet group, TFs SREBF2, SREBF1, and ATF6 were inferred to be the most repressed, while ATF6, FOXA1, and CREB1 were the most decreased in the PFOS treatment group (**Figure 7B-C**). In PS models, SPI1, JUN, and NFKB1 were inferred to have the largest increases in activity in the CDAHFD group, while SPI1, AHRR, and NFKB1 were the most increased with TCDD treatment (**Figure 7B-C**). Of the 33 TFs showing inferred changes in activity in the CS models, 8 were exclusive to these models and showed concordant directionality (**Figure 7D**). Notably, MYC was decreased in the CS models only while NR1H2 (aka LXRβ) was the only TF with inferred increased activity exclusive to the CS models. Collectively, 169 TFs were inferred as differentially activated in the PS models, 81 of which were exclusive to these models. Among these, ESR1, ELF1, TAF1, MBD2, FOXQ1, GATA2, and NFATC3 had inferred increased activity unique to the PS models while ZNF382 was the only TF exclusively decreased in both PS models.

## 4. Discussion

Despite being a reproducible feature of MASLD models, differences in the zonation of steatosis onset have largely been overlooked as indicators of mechanistically distinct disease subtypes. To elucidate the characteristics that drive zone-selective steatosis, this study leveraged pairs of zone-selective steatosis models that were mediated by distinct etiological factors under experimental conditions that produced the onset of steatosis without progression of steatohepatitis and fibrosis. By integrating nutrient-driven and toxicant-driven etiological factors, our strategy aimed to distinguish model-specific responses from conserved biological mechanisms.

Using our experimental design, the GAN diet produced panlobular steatosis as early as 6 weeks but was shown to elicit a centrilobular onset at 2 weeks. Therefore, we used GAN as a representative CS model. The remaining models showed expected patterns of steatosis. A quantitative framework that anchors immunofluorescence to established zonation markers enabled us to refine conventional histological assessments, providing further evidence that each MASLD model differs in their zonal patterns of disease onset. Our analysis focused on the spatial gradient rather than quantitative signal as autofluorescence, which was greater in the centrilobular region, presented unique challenges in robustly capturing the centrilobular steatosis of the PFOS model. However, despite the autofluorescence, it is evident that the quantitative framework complements other efforts aimed at investigating functional zonation in an unbiased manner [36].

Irrespective of etiological factor (diet or toxicant), five genes were identified as robust discriminating factors between the PS and CS models. Induction of *Acaa1b* and *Hsd17b10* in CS models suggests increased lipid catabolism. The peroxisomal β-oxidation pathway is a downstream target of PPARα signaling and a purported target of PFOS [44], while induction by GAN likely reflects a compensatory response to increased lipid levels. Simultaneously, CS models showed enrichment of lipogenesis suggesting an imbalance in the synthesis and breakdown of lipids. Disproportionate upregulation of both metabolic functions is observed in other models of steatosis [45]. In contrast, repression of *Acaa1b* and *Hsd17b10*, as well as lipogenesis pathways, in PS models suggests that both lipid synthesis and catabolism are impaired.

*Inmt* and *Tpmt*, two methyltransferases, were induced in CS models and repressed in PS models. *Inmt* N-methylates indoles such as tryptamine in the tryptophan metabolism pathway and its portal-specific repression suggests a decrease in the metabolism of tryptamine, an endogenous aryl hydrocarbon receptor (AHR) agonist [46]. Both PS models exhibit significant upregulation of the *Ahr* gene and activation of AHRR, a known compensatory response to AHR activation [47]. Moreover, increased activity of AHR is reported for both TCDD and CDAHFD [48,49], implicating it as representative pathway of periportal steatosis. Notably, PS models also showed repression of the methyltransferases *Gnmt* and *Bhmt* which were unchanged in CS models, both of which maintain methyl group homeostasis [50]. Both TCDD and CDAHFD are shown to perturb one-carbon metabolism, and consequently alters phosphatidylcholine levels impairing lipid export via VLDL [51,52]. In agreement, hepatocyte-specific knockout of *Faf2* (UBXD8) which regulates ApoB mediated VLDL export induces periportal steatosis in a typically centrilobular steatosis model [18].

Interestingly, the estrogen receptor α (ESR1 *aka* ERα) was inferred as activated in the PS models while unchanged in the CS models. We used male mice as they are most susceptible to MASLD, in part due to estrogen signaling in females playing a protective role against hepatic lipid accumulation [53]. Estradiol (E2) administration in a rat panlobular steatosis model found sparing of fat accumulation in the centrilobular region by E2 [54], suggesting that ESR1 activation in our PS models may have also prevented steatosis from expanding into the centrilobular region. These findings also suggest that susceptibility to zone-selective steatosis, in addition to MASLD itself, may be sexually dimorphic.

PS models additionally showed much more rapid disease progression with the development of inflammation. Quantitative analysis of ADGRE1 (F4/80)-positive macrophages found spatial redistribution marked by a loss of zone-bias. PS models also had increases in serum ALT activtiy reflecting greater liver injury compared to CS models. Several inflammation related pathways such as NFkb signaling, natural killer cell-mediated cytotoxicity, chemokine signaling, as well as B and T cell receptor signaling were induced in PS models. However, many of the inflammation pathways were also induced in the GAN group despite the absence of inflammation at 12 weeks or increases in ALT suggesting that at the given time point the liver may have started progressing towards more severe pathologies.

No changes were seen in either quiescent (GFAP-positive) or activated (ACTA2/αSMA-positive) HSCs consistent with capturing disease onset. However, *Bco1* catalyzing the metabolism of β-carotene to vitamin A, which is primarily stored by HSCs, was the only gene showing induction in PS models and repression in CS models. A double knockout of *Bco1/Bco2* promotes lipogenesis [55], consistent with CS models but conflicting with observations in PS models. Overexpression of *Bco1* in adipocytes leads to reduced adiposity, and this role in the regulation of lipid homeostasis may reflect its role in periportal steatosis conditions [56]. Further studies are needed to investigate the role of vitamin A metabolism in MASLD onset.

Other studies have suggested that perturbation of zonation morphogens is associated with MASLD. There was no evidence of perturbation of either Wnt/ß-catenin or Hippo pathways in our GSEA results. Moreover, zonation markers ASS1 and GLUL maintained their expected localization in all treatment groups with only modest shifts in the midzone reflecting small modulation of boundaries and no global loss of zonation reported at later stages of the disease [6,57,58]. These findings suggest that regulators of zonation likely remains unaffected until more severe pathologies emerge, although zone-specific changes in metabolic function are likely to occur.

Computational modeling has previously been the primary method used to explore why lipid accumulation may occur in a zone-selective manner. Schleicher et al. [59] found that the oxygen gradient allows for greater fatty acid oxidation in the periportal region resulting in centrilobular steatosis, but that whether fatty acid uptake was saturable or linear also determined in which zones steatosis was observed. Lipid export was found not to be a major driving factor. Conversely, Ashworth et al. [60] found VLDL export to be an important driver of lipid accumulation zonation in addition to fatty acid uptake. Our study suggests that both models capture some key aspects of zone-selective steatosis. Overall, we find that lipid uptake does not appear to be a major factor as it was strongly induced in all models. However, induction of lipogenesis and lipid catabolism was representative of CS models while its repression was consistent in PS models. In PS models, consistent with previous reports, steatosis appears to be driven by impaired VLDL export, although perturbation of estrogen signaling may also be contributing to sparing of the centrilobular hepatocytes.

While the presented work provides compelling evidence that distinct metabolic pathways are associated with centrilobular and periportal steatosis, additional functional studies are needed to determine whether perturbation of biosynthesis and breakdown, versus the impairment of lipid export, are the mechanistic differentiator between these apparent MASLD subtypes. This study is limited in the number of time points and the ability to perfectly match disease states, but by leveraging very distinct etiological factors we can begin to identify patterns that are common within disease models rather than etiology specific. Collectively, we provide evidence that zone-selective steatosis reflects mechanistically distinct disease subtypes, each resulting in differences in pathogenesis which could have important implications in disease management and intervention.

## CRediT authorship contribution statement

**Jaide Mickel:** Methodology, Validation, Formal Analysis, Investigation, Data Curation, Writing – Original Draft, Writing – Review & Editing, Visualization. **Ashley Gilbert:** Formal analysis, Investigation, Writing – Original Draft, Writing – Review & Editing, Visualization. **Srijana Shrestha:** Formal analysis, Investigation, Writing – Original Draft, Writing – Review & Editing, Visualization, **M. Yasir Zahoor:** Investigation, Writing – Review & Editing. **Keji Yuan:** Formal analysis, Software, Writing – Review & Editing. **Jack R Harkema:** Formal analysis, Writing – Review & Editing. **Rance Nault:** Conceptualization, Resources, Data Curation, Writing – Review & Editing, Supervision, Project administration, Funding acquisition.

## Acknowledgements

This study was supported by start-up funds to RN from Michigan State University. MYZ is supported by a Fulbright fellowship. SS is partially supported by the MSU Clifford Humphrys Fellowship for Preservation of Water Quality in The Great Lakes.

## Abbreviations

AF: Alexa fluor
CDAHFD: choline-deficient, L-amino acid-defined, high-fat diet
CON: control
CS: centrilobular steatosis
DEG: differentially expressed gene
FFPE: formalin-fixed, paraffin-embedded
FLINO: fluorescence intensity normalization
GAM: generalized additive model
GAN: Gubra-Amylin NASH diet
GSEA: gene set enrichment analysis
H&E: hematoxylin and eosin
HSC: hepatic stellate cell
IBEX: iterative bleaching extends multiplexity
ITP: interval testing procedure
MASLD: metabolic dysfunction-associated steatotic liver disease
NES: normalized enrichment score
PCA: principal component analysis
PFAS: per-and polyfluoroalkyl substances
PFOS: perfluorooctane sulfonic acid
PND: postnatal day
PS: periportal steatosis
RLW: relative liver weight
RNA-seq: RNA sequencing
TCDD: 2,3,7,8-tetrachlorodibenzo-p-dioxin
TF: transcription factor
ZT: Zeitgeber time

## Supplementary Tables & Figures

**FILE S1: Interactive 3-dimensional PCA plot of transcriptomic data.**

**TABLE S1:** List of key resources used to generate the presented data. A Research Resource Identifier (RRID) is provided when available.

**TABLE S2:** Histopathology scores and incidence by treatment group. The median severity score and number of animals in each group are shown for individual zonated pathology. Significant differences (p ≤ 0.05) were determined using a Kruskal–Wallis test followed by Dunn’s *post hoc test* for comparison to the CON group. Empty cells indicate that the pathology was not assessed in the group.

**TABLE S3:** Differential expression across all treatment groups compared to CON mice.

**TABLE S4:** Unfiltered gene set enrichment analysis normalized enrichment scores and adjusted p-values across all treatment groups.

**TABLE S5:** Unfiltered enrichment scores for DecouplR transcription factor activity analysis and adjusted p-values for the GAN, PFOS 1, CDAHFD, and TCDD 3 groups.

**FIGURE S1:**
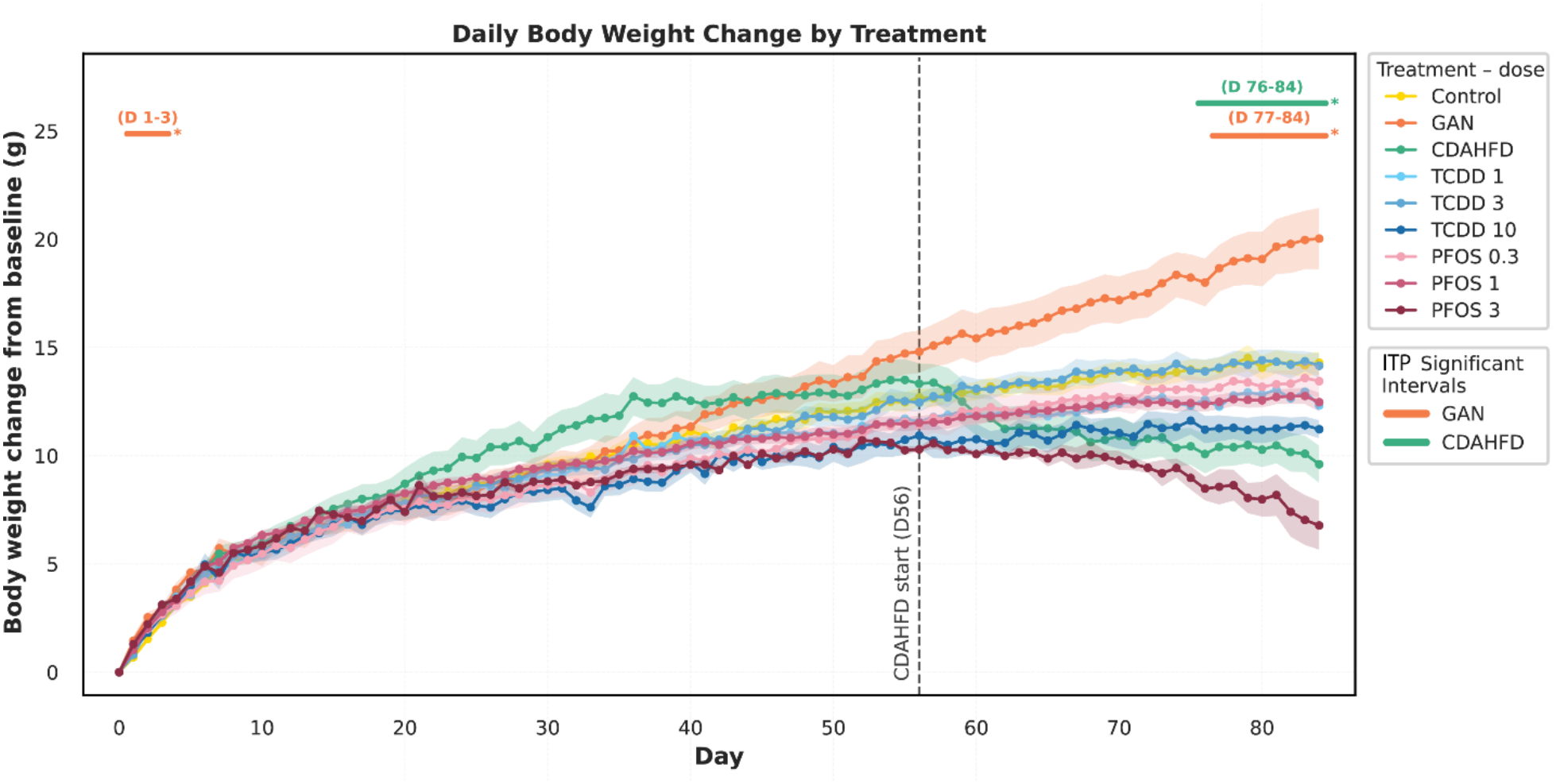
Daily body weight change by treatment group. Daily change in body weight (g) relative to individual matched weights on day 0. Lines and ribbons represent the mean and the SEM, respectively, for each group of 3 – 15 replicates. The dashed line indicates the start day for the CDAHFD diet (day 56).

**FIGURE S2:**
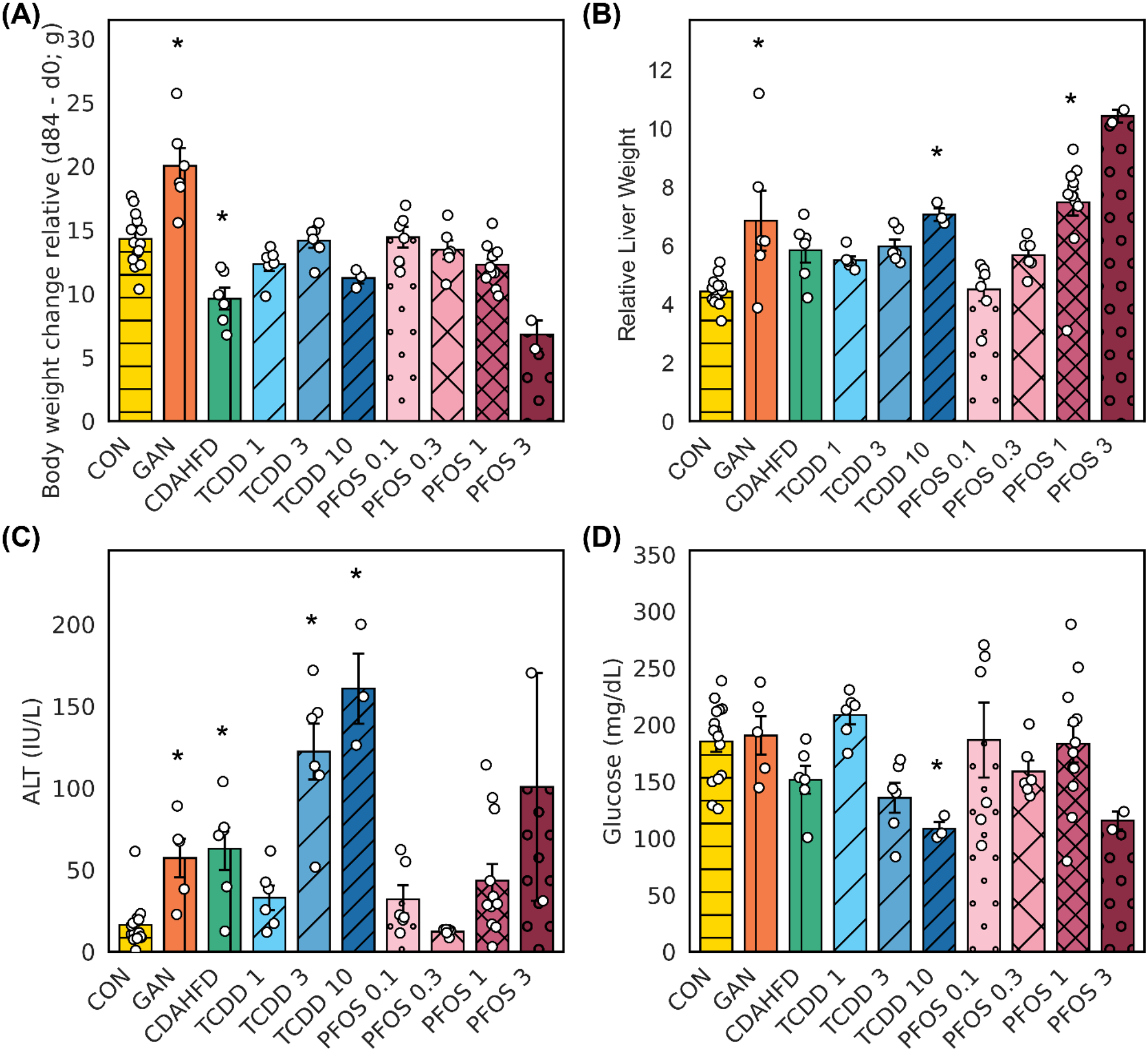
Gross pathology and clinical chemistry across steatosis models. (A) Body weight change at day 84 (terminal) relative to day 0. (B) Relative liver weight (RLW; liver weight normalized to body weight). (C) Serum alanine aminotransferase (ALT) activity. (D) Serum glucose levels. Bars represent mean ± SEM, with individual biological replicates shown as open circles. All treatment groups are shown; however, the PFOS 3 mg/kg/day group was excluded from statistical analyses due to overt toxicity. Statistical significance was determined by one-way ANOVA followed by Dunnett’s post hoc test (A–C) or Welch’s with Holm correction (D). Asterisks (*) indicate significant differences compared with the CON group (p ≤ 0.05).

**FIGURE S3:**
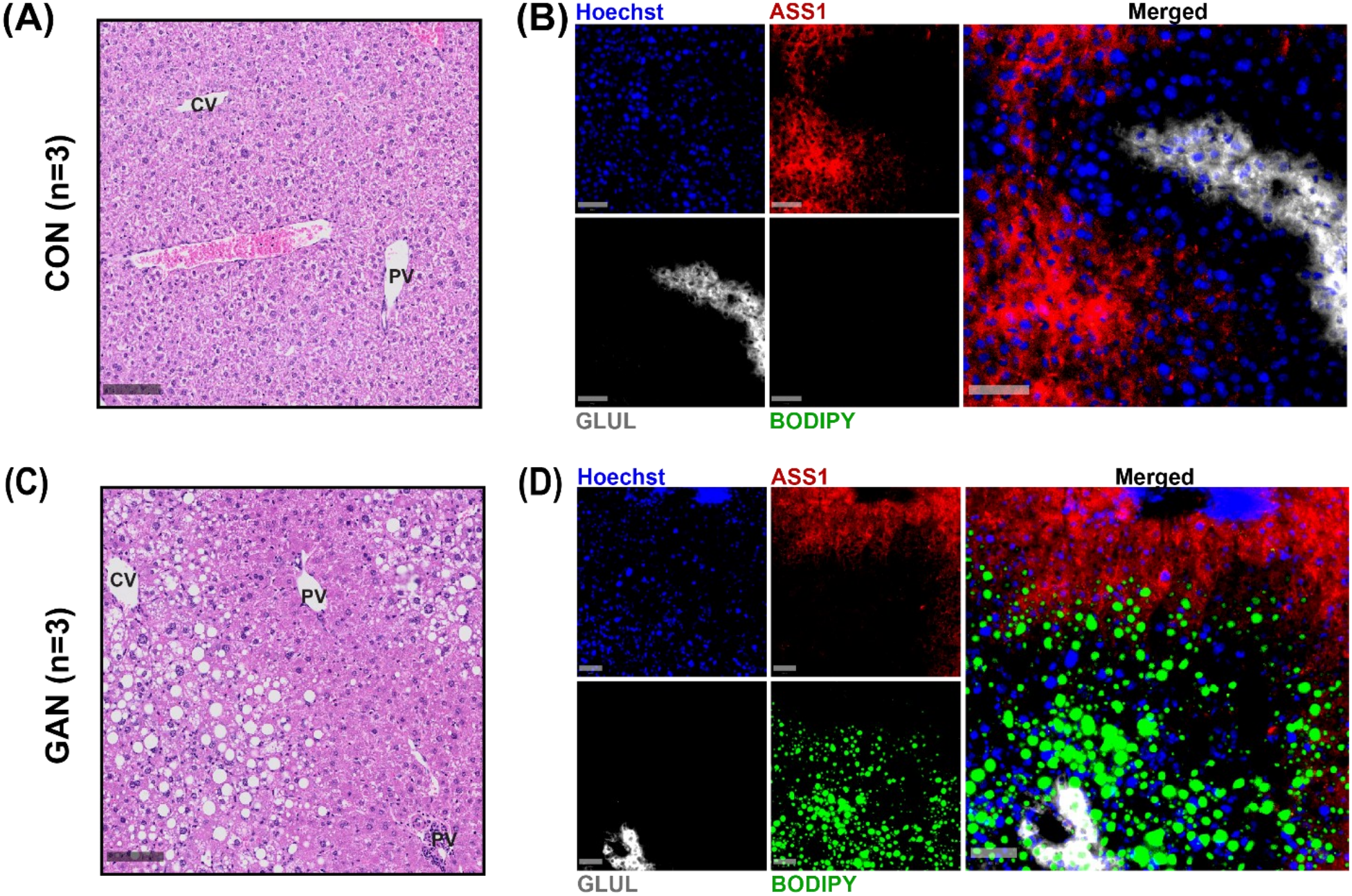
Histological and immunohistochemical evaluation of 2-week GAN treatment. Representative photomicrographs of liver sections from control mice (A, B) and mice fed the GAN diet for 2 weeks (C, D), stained with H&E (A, C) or imaged using IBEX (B, D). Expanded IBEX images (right) show merged nuclear, zonation marker, and neutral lipid staining (Hoechst, blue; ASS1, red; GLUL, white; BODIPY, green). Scale bars represent 100 µm for H&E and 64 µm for IBEX images. Whole-slide images for all biological replicates are available in the BioImage Archive (*embargoed*).

**FIGURE S4:**
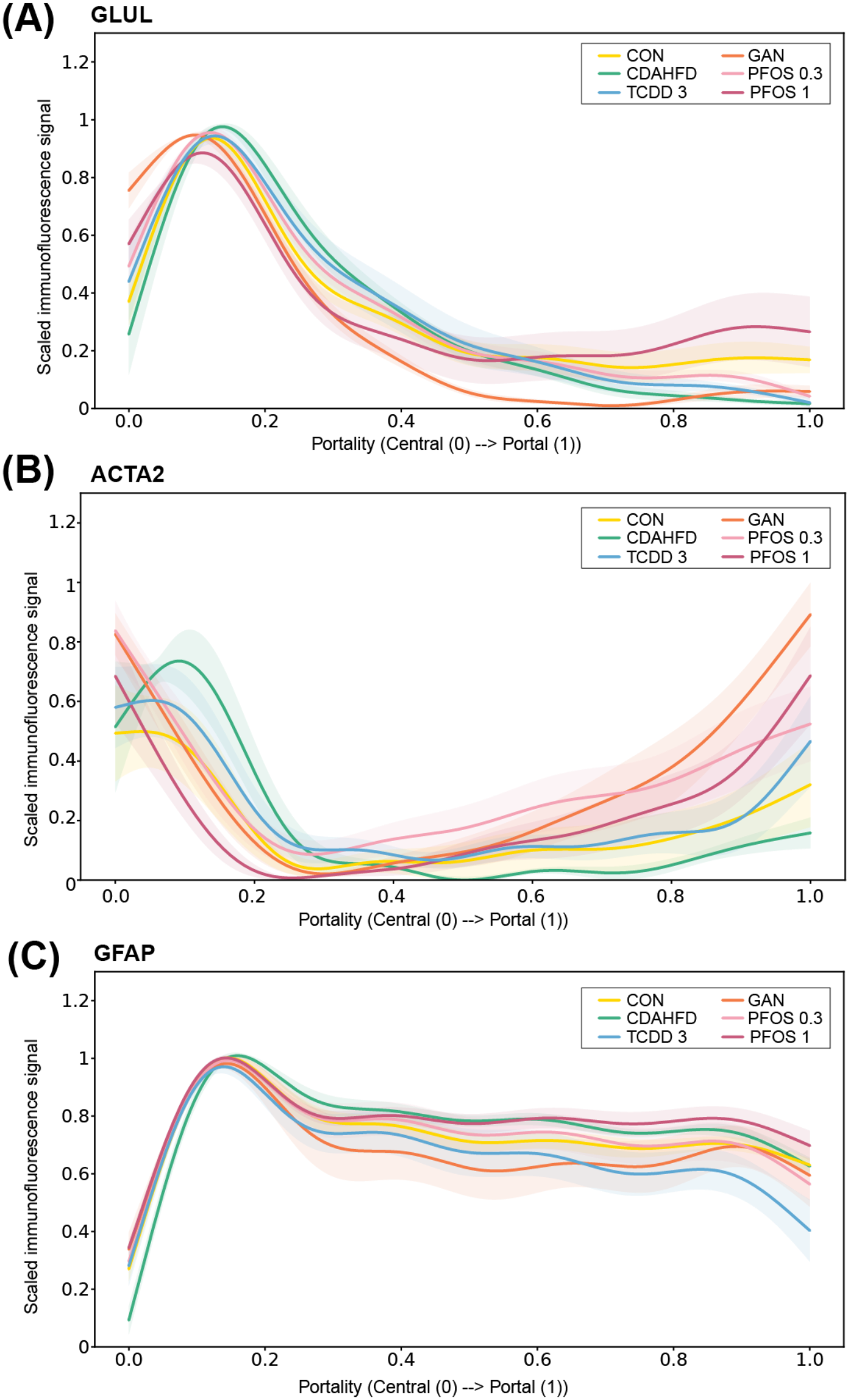
Zonal distribution of IBEX immunofluorescence channels not changed by treatment. Generalized additive model (GAM) fitted curves showing normalized signal for (A) GLUL, (B) GFAP, or (C) ACTA2 across the periportal-centrilobular axis. A portality score of 0 represents the central region and 1 represents the portal region. Shaded ribbons represent confidence intervals.

